# Context-dependent roles of ESX-1 secreted substrates EspE and EspA in host membrane damage by *Mycobacterium marinum*

**DOI:** 10.64898/2026.12.09.772570

**Authors:** S. Peters, M.P.M. Damen, M.A.H. Oudejans, L. Waanders, C.P. Kuijl, S.R. Piersma, C.R. Jiménez, C.M. Bunduc, E.N.G. Houben

## Abstract

Mycobacteria utilize specialized type VII secretion systems (T7SSs) to transport protein substrates across their uniquely hydrophobic cell envelope. The ESX-1 subtype is critical for the intracellular life cycle of *Mycobacterium tuberculosis* and *Mycobacterium marinum*, where it mediates phagosomal rupture to provide access to the host cytosol. In this study, we investigated the secretion mechanisms and function of two closely related ESX-1 substrates, EspE and EspA, in *M. marinum*. Affinity purification revealed that EspE forms a ∼150 kDa complex in the bacterial cytosol, consisting of EspE, its secretion partner EspF, and two chaperones, i.e. EspH and EspL. Secretion and secretome analyses demonstrated that EspE depends on each of these interaction partners for stability or secretion, whereas a frameshift mutation in *espE* revealed that EspE itself was dispensable for the secretion of all other ESX-1 substrates except EspF. Deletion and domain-replacement studies further revealed that the C-terminus of EspE is essential for protein stability and secretion. Intriguingly, the *espE* frameshift mutant completely lacked hemolytic activity yet retained wild-type levels of macrophage killing. Similar to EspE, affinity purification showed that EspA forms ∼150 kDa complex, containing the paralogous proteins of EspF and EspH, i.e. EspC and EspD, as well as the chaperone EspL. These findings identify EspL as a potential cytoplasmic chaperone shared between both substrate complexes. In contrast to the *espE* mutant, an *espA* frameshift mutant remained fully hemolytic. Despite these distinct hemolysis phenotypes, both single mutants displayed reduced phagosomal membrane-disrupting activity during macrophage infection. Notably, an *espE/espA* double mutant exhibited a severe defect in membrane lysis in both assays, comparable to that of an *esx-1* core component mutant. Collectively, our data suggests that EspE and EspA have a functional overlap in damaging host membranes in *M. marinum*, highlighting the complexity of ESX-1-dependent virulence and regulatory mechanisms.

## Introduction

The genus Mycobacterium is known worldwide due to its notorious and highly pathogenic member *Mycobacterium tuberculosis*. The prevalence of tuberculosis and other mycobacterial infections emphasizes the need to understand the virulence mechanisms of pathogenic mycobacteria. Upon uptake by macrophages, bacteria reside in a phagosomal compartment (1,2), where efforts are made to eliminate them by reducing the pH level, releasing antimicrobial molecules, and limiting nutrient sources. These strategies clear many infections. However, over the course of evolution, several pathogenic mycobacteria, such as *M. tuberculosis* and the fish pathogen *Mycobacterium marinum*, have developed counter mechanisms to survive within this harsh environment (3–5). An important mechanism for intracellular survival is rupturing the phagosomal membrane to get access to the host cytosol. The ESX-1 secretion system is crucial for this process and has therefore been a major focus of investigation (4,6–8).

The ESX-1 system is one of five type VII secretion systems (T7SSs) found in mycobacteria that mediate passage of substrates over the specific diderm mycobacterial cell envelope without losing membrane integrity (9). The system secretes over ten different substrates which can be subdivided into four protein families, namely the Esx/WxG100, PE, PPE and Esp protein families. While specific Esx, PE and PPE proteins are also secreted by the other ESX systems, the Esp substrates are exclusively associated with the ESX-1 system (9). Typically, T7SS substrates are secreted as folded heterodimers, in which one partner contains a YxxxD/E secretion signal and the other partner carries a conserved WxG motif. The dimerization interface of these heterodimers shows a typical four-helix bundle where the YxxxD/E and WxG motifs come in close proximity of each other (10–14). PE/PPE heterodimers contain an additional hydrophobic tip, which interacts with a dedicated chaperone, called EspG (11,12,15). For the Esp proteins, limited structural information is available (14). However, several have been implicated to be involved in virulence (16–26).

Over the years, various ESX-1 substrates have been identified to be important for the infection cycle of mycobacteria. For a long time, it was believed that EsxA was the main contributor in the process, including phagosomal rupture (6,8,16,27), although several studies show the involvement of other ESX-1 substrates, including EspE, suggesting EsxA-independent virulence mechanisms (16,25,28–32). In *M. marinum*, EspE is a dominant cell surface protein (33) Fitting with its localization and abundance, this protein is required for contact-dependent hemolytic activity by *M. marinum* and for optimal growth inside macrophages of both *M. tuberculosis* and *M. marinum* (34). Intriguingly*, espE* has been duplicated together with downstream genes *espF* and *espH* in many mycobacteria, including *M. tuberculosis* and *M. marinum*. This duplication created the *espACD* locus, which is located outside of the *esx-1* gene cluster (6,35,36). While in *M. tuberculosis*, deletions in this locus abolish EsxA secretion and virulence, similar deletions had no impact on EsxA secretion in *M. marinum* (17,20,22,37). Recently, Collars et al. showed that EspE and EspA are reciprocally regulated in response to pH in *M. marinum*, indicating the ability to switch ESX-1 secretion patterns based on external cues (38). However, the exact functions of EspE and EspA remain unclear.

In this study, we analyzed the mechanism of secretion and function of EspE and EspA in *M. marinum*. Using affinity purifications and mass spectrometry, we identified the cytosolic interaction partners of both ESX-1 substrates, showing they share chaperone EspL. Using frameshift mutants generated using the CRISPR1-Cas9 system, we additionally tested the role of EspE and EspA in virulence by evaluating hemolytic activity, macrophage toxicity, and phagosomal damage. These analyses show the importance of EspE and EspA during different phases of the infection cycle of *M. marinum*.

## Results

### EspE binds partner protein EspF and a chaperone complex composed of EspH and EspL in *M. marinum* cytosol

We initiated this study by examining the secretion requirements and biological function of ESX-1 substrate EspE. We assessed its requirements for secretion by analyzing its interactions in the cytosol of *M. marinum*. After subcellular fractionation of *M. marinum* WT, the cytosolic fraction was subjected to Blue Native PAGE (BN-PAGE) analysis. Subsequent immunostaining using the anti-EspE antibody revealed that EspE formed a complex of approximately 150 kDa (Fig. 1A, lane 1). In a mutant of the core complex component *eccC_a1_* mutant (39), the same cytosolic complex was observed, showing that this EspE-containing complex is stably formed, independent of a functional ESX-1 system (Fig. 1A, lane 2). To analyze the composition of the complex, we expressed the *M. marinum* EspE-strep and EspF from the same plasmid in the *M. marinum* Δ*eccC_a1_* mutant, allowing the purification of the cytosolic complex. The same mutant containing the identical plasmid but without the Strep-tag sequence was used as a negative control. BN-PAGE analysis of purified EspE-strep showed a similar complex as seen for endogenous EspE (Fig. 1B, lane 2), whereas no complex was detected in the negative control (Fig. 1B, lane 1).

**Figure 1.**
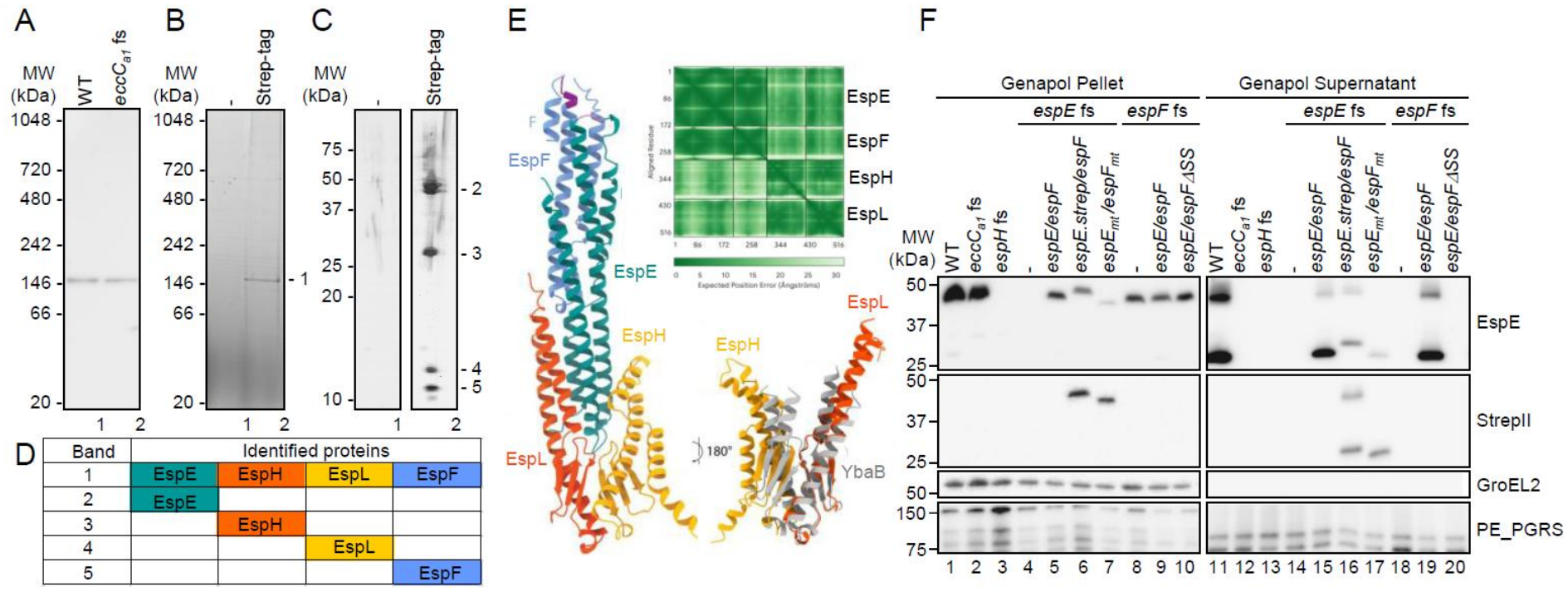
EspE complex formation and secretion requirements. (**A-D**) Affinity purification on *M. marinum* WT and an *eccC_a1_* fs mutant + pSMT3::*espE.strep*/*espF*. **(A)** Immunostaining of soluble fraction of WT and *eccC_a1_* fs mutant after separation by BN-PAGE using an anti-EspE antibody. **(B)** Coomassie Brilliant Blue staining of soluble fraction after separation by BN-PAGE of *eccC_a1_* fs mutant strains complemented with pSMT3::*espE.strep*/*espF* without (-) and with Strep-tag. **(C)** Silver stain of the ∼150 kDa complex isolated from the gel under (B), together with the corresponding gel fragment from the negative control, after 2D BN/SDS-PAGE separation. **(D)** Identified proteins in protein bands using mass spectrometry; numbers correlate to annotated bands in (B) and (C). **(E)** Template-free structure prediction of EspE, EspF, EspH and EspL using AlphaFold3 (left) together with the Alphafold Predicted Aligned Error plot. The disordered C-terminal domain of EspE (residue 180-418) and N-terminal domain of EspH (residue 1-66) are omitted. Overlay of the EspH/EspL structure prediction with the YbaB homodimer of *Escherichia coli* (PDB 1PUG) (right). **(F)** SDS-PAGE and immunostaining of the Genapol pellet and Genapol supernatant fractions of *M. marinum* WT and *espE*, *espH* and *espF* fs mutants without and with various complementation constructs. Proteins were visualized with an anti-EspE, anti-StrepII, anti-GroEL2 and anti-PGRS antibodies.

The complex was subsequently subjected to 2D BN/SDS-PAGE to examine its composition. For this, the ∼150 kDa complex was excised from the BN-PAGE gel, treated with SDS to induce complex dissociation and the complex components were subsequently separated by SDS-PAGE analysis. Four different protein bands were specifically observed for the complex sample (Fig. 1C, lane 2), while no proteins were detected in the negative control (Fig. 1C, lane 1). LC-MS/MS analysis of the ∼150 kDa BN-PAGE band and the individual protein bands observed after 2D BN/SDS-PAGE showed that its secretion partner EspF and its chaperone EspH were co-purified together with EspE (Fig. 1D). These findings are in line with previous reports that both proteins are required for the secretion of EspE (34,40). Surprisingly, the fourth protein band observed after 2D BN/SDS-PAGE analysis was EspL, which is a homologue of EspH. Importantly, EspL has previously been shown to be required for stable expression of EspE, very similar to EspH, suggesting they both are chaperones of the EspE/EspF dimer (41,42). Subsequently, we did a template-free protein complex prediction of EspEFHL using Alphafold3 (43–45), which confirmed these four proteins are able to form a complex together with high confidence (Fig. 1E). In the predicted complex, EspE and EspF are arranged into a four-helical bundle, which is typical for T7SS substrates. Intriguingly, EspH and EspL form a dimeric chaperone-like complex that binds to the tip of EspE at a similar position as to where the EspG chaperone binds to the helical tip of PE/PPE heterodimers (11,12,46). The predicted structures and dimerization interface of EspH and EspL are similar to those of homodimeric YbaB, a conserved DNA-binding protein in prokaryotes (Fig. 1E). Interestingly, the observed size of the cytosolic EspE complex (∼150 kDa) does not agree with the molecular weight of the predicted complex (86 kDa) with the four proteins present in a 1:1:1:1 stoichiometry. This suggests that the predicted heterotetramer dimerizes in the cytosol, similar as we previously heterodimer together with EspF, and interacts with an EspH/EspL chaperone complex in the cytosol of *M. marinum*.

### EspE depends on EspF and EspH for secretion and stability, respectively

To study the requirements for secretion of EspE, an *espE* frameshift (fs) mutant was made in *M. marinum* using the CRISPR1-Cas9 gene-editing tool (47). This mutant had a 5 base pair (bp) deletion at position 162, resulting in an early stop codon after 79 amino acids (Fig. S1A). In *M. marinum* WT, EspE was efficiently exported to the cell surface, as seen by extracting cell surface proteins using the mild detergent Genapol X-080, while the protein could also be detected in the non-extractable bacterial pellet fraction (Fig. 1F, lanes 1 and 11). On the cell surface, EspE is probably partially processed as a second, lower protein band was detected using the anti-EspE antibody (Fig. 1F, lane 11). Notably, the processing of EspE is not always observed(48), suggesting this is dependent on slight variations in growth conditions and/or sample preparation. As expected, EspE was no longer detected in either of these fractions in the *espE* fs mutant (Fig. 1F, lanes 4 and 14). Episomal expression of *espE* and *espF* restored both production and secretion of EspE in the *espE* fs mutant (Fig. 1F, lane 5 and 15) (Table S1 and S2). Importantly, introduction of a C-terminal Strep-tag on EspE, used for the affinity purification, did not interfere with this complementation phenotype (Fig. 1F, lane 6 and 16). Complementation with the *espE* and *espF* orthologues of *M. tuberculosis*, with a C-terminal Strep-tag on EspE_mt_, resulted in stable production and secretion of EspE_mt_ in *M. marinum* (Fig. 1F, lanes 7 and 17). Only the processed form of EspE_mt_ could be detected in the cell surface fraction, suggesting that the *M. tuberculosis* orthologue is more efficiently processed in *M. marinum*. While processed EspE_mt_ was detected at comparable levels to that of EspE_mm_ using the anti-StrepII antibody, this form was less detected by the anti-EspE antiserum, probably due to differences in recognized epitopes, *i.e.* the anti-EspE antiserum was raised against EspE_mm_.

To investigate the requirements for EspE secretion, we used *espH* and *espF* fs mutants (Fig. S1B and C), confirming previous reports that both genes are required for the secretion of EspE (34,40). As EspE was no longer detected in the absence of EspH, this protein is critical for stabilizing the EspE/EspF heterodimer, reminiscent of the role of EspG proteins (Fig. 1F, lanes 3 and 13). Deletion of *espF* did not affect the stability of EspE but did completely block its secretion to the cell surface (Fig. 1F, lanes 8 and 18). Interestingly, deletion of the final 17 amino acids of EspF, which includes the YxxxD/E secretion motif, already abrogated EspE secretion, indicating that the secretion of EspE is dependent on the secretion of EspF (Fig. 1F, lane 20), similarly as has been observed before for PE/PPE substrates (15).

### EspE is required for lysis of red blood cells, but is dispensable for macrophage killing

Next, we investigated the role of EspE in host-pathogen interactions. To be able to do so, we first investigated the effect of the *espE* fs mutation on the secretion of other ESX-1 substrates by analyzing the surface proteome as well as the culture supernatant by mass spectrometry. As observed before for the secretion fraction (37), the only proteins that were absent in both these fractions were EspE and EspF, while all other ESX-1 substrates were secreted at WT levels. This shows that EspE is not required for the secretion of other ESX-1 substrates (Fig. 2A), reducing the possibility that phenotypic changes induced by the mutation could be due to altered secretion of other ESX-1 substrates.

**Figure 2.**
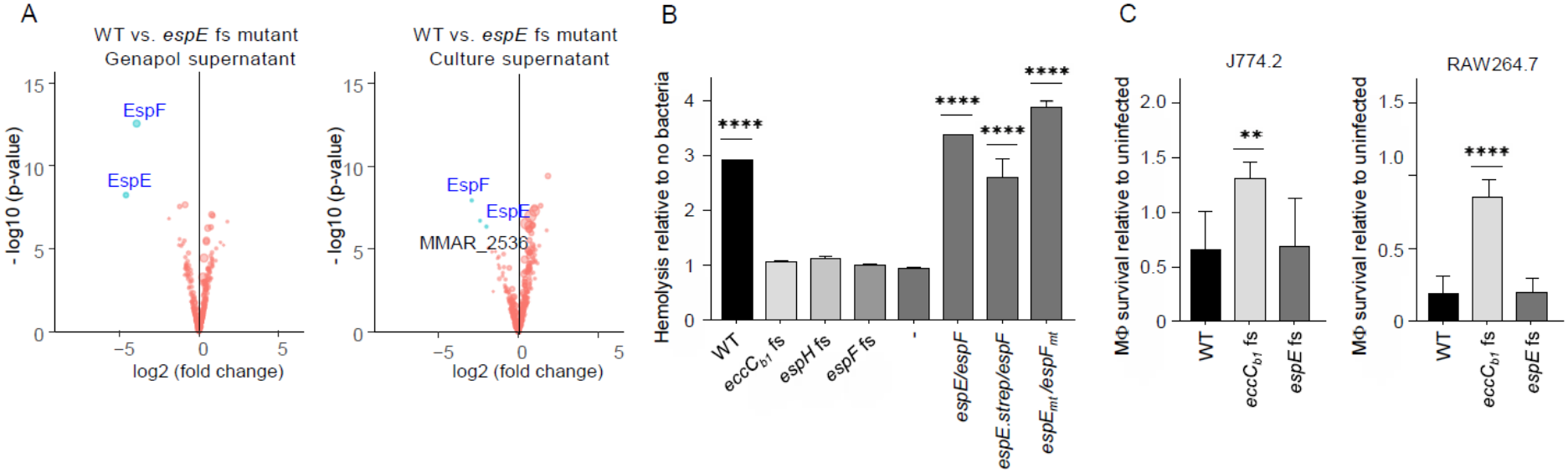
**(A)** Quantitative proteomics analysis of Genapol-extracted and secreted fractions of the *espE* fs mutant compared to the WT strain. Proteins that show a log2 fold change > 2 and a -log10 p-value > 5 compared to the WT are indicated as blue dots. Size of the dots is correlated to the number of detected spectral counts. **(B)** Hemoglobin release after incubation of sheep red blood cells with *M. marinum* WT, *eccC_b1_* fs, *espF* fs, *espE* fs mutant strains, and *espE* complementation strains after 3 hours post-infection (hpi). Significance is indicated relative to *eccCb1* fs mutant, **** <0.0001. Data is based on technical triplicates and is representative of three independent experiments. **(C)** Viability of J774.2 and RAW264.7 macrophage (MΦ) cells after 48 hpi with *M. marinum* WT, *eccC_b1_* fs and *espE* fs mutants with a multiplicity of infection (MOI) of 1. Live cells were quantified by measuring the reduction of resazurin at 600 nm emission. Data includes measurements from seven independent experiments. Significance is indicated relative to the WT: ****<0.0001 and ** <0.01.

*M. marinum* is able to disrupt the plasma membrane of red blood cells in an ESX-1-dependent manner. During infection, *M. marinum* is able to damage the phagosomal membrane to invade the cytosol in an ESX-1 dependent manner and hemolytic activity is commonly used as an indication for this phenomenon. We observed that the mutation in *espE*, *espF* or *espH* completely abolished this activity (Fig. 2B), similar to previous observations (34,40). The specific absence of EspE and EspF secretion in the *espE* mutant resulted in comparable diminished levels of ESX-1-mediated red blood cell lysis as to the *eccC_b1_* fs mutant control. Complementation of the mutant with episomal *espE-espF*, or a version in which EspE is C-terminally tagged with a Strep-tag, restored hemolysis to WT levels, highlighting that the epitope-tagging of EspE did not interfere with this activity. This function is conserved in *M. tuberculosis,* since the introduction of *espF_mt_-espE_mt_-strep* similarly restored the hemolysis defect of the *espE* fs mutant. Taken together, these data suggest that either EspE, EspF or both are involved in the lysis of red blood cells. This is in line with the observation that EspE and EspF are highly abundant cell surface proteins in *M. marinum* (33) and that hemolysis takes place in a contact-dependent manner (49).

Upon damaging the phagosomal membrane during infection using the ESX-1 system, *M. marinum* is able to invade the cytosol, which ultimately results in macrophage cell death. To assess the impact of the *espE* mutation on mycobacterial infection, we tested the ability of the *espE* fs mutant to kill host macrophages, using two different mouse derived cell lines. Surprisingly, the *espE* fs mutant was still able to kill both macrophage cell lines to a similar extent as the WT strain, while a mutation in the ESX-1 core component gene *eccC_b1_* diminished the ability of *M. marinum* to induce cell death (Fig. 2C). Apparently, *espE* is dispensable for this virulence phenotype, a finding that contrasts with the importance of this gene in host membrane disruption in the hemolysis assay. We hypothesized that its paralogous ESX-1 substrate EspA may fulfill a context-dependent role overlapping with that of EspE in host membrane lysis.

### EspA forms a similar sized tetrameric intracellular complex with binding partner EspC, and intracellular chaperones EspD and EspL

During evolution, *espE*, *espF* and *espH* have been duplicated in many *esx-1*-containing mycobacterial species, creating the genes *espA*, *espC* and *espD*, respectively, which together form a gene cluster separate from the *esx-1* locus. This gene cluster has been widely studied in *M. tuberculosis* as it is extensively regulated and crucial for ESX-1-mediated secretion in this species (17,20,22). Interestingly, mass spectrometry analysis has previously revealed that *espA* is dispensable for secretion of all other substrates in *M. marinum* (37), similar as observed for *espE*. This provides the opportunity to investigate the role of EspA in virulence more directly. In line with their homology to EspE, EspF, and EspH, EspA, EspC, and EspD are predicted with high confidence to form an analogous complex, also including the chaperone EspL (Fig. 3A). This suggests that both substrate complexes interact with the same chaperone. To assess this, an *espA* fs mutant was generated in *M. marinum* again using CRISPR-Cas9 interference, resulting in a deletion of 17 bp at location 174 leading to an early stop codon after 76 amino acids (Fig. S1D). We subsequently used this mutant to investigate the intracellular interactions of EspA by complementing the *espA* fs mutant with an episomal vector expressing EspA.strep/EspC/EspD, or an empty vector as a negative control. After cytosolic fractionation and affinity purification, samples were subjected to BN-PAGE followed by immunostaining with the Strep-antibody. Here, we could observe a specific complex of ∼150 kDa for the EspA.strep/EspC/EspD complementation condition (Fig. 3B), which is indeed a similar size as the EspE complex. Subsequent mass spectrometry analysis indicates that, although the low purification yield resulted in substantial background contamination, the complex consists of EspA, EspC, EspD, and EspL, as predicted (Table S4). In summary, EspE and EspA form similar complexes in the cytosol and share chaperone EspL.

**Figure 3.**
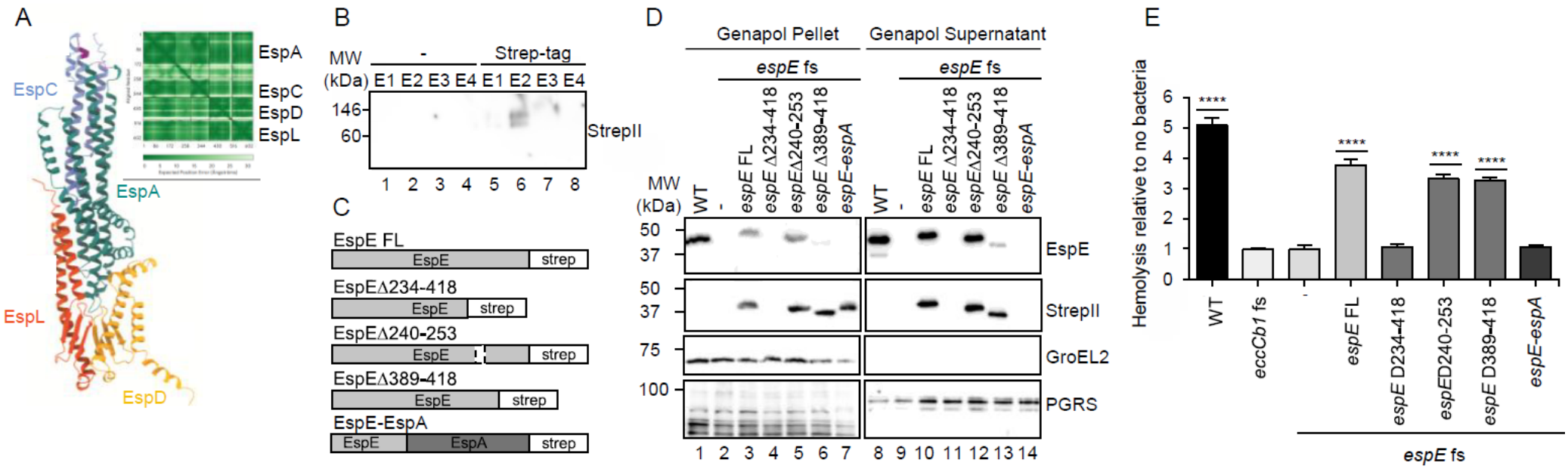
**(A)** Template-free structure prediction of EspA, EspC, EspD and EspL using AlphaFold3 together with the Alphafold Predicted Aligned Error plot. **(B)** BN-PAGE and Immunostaining of EspA-strep complex using an anti-Strep antibody, purified by affinity purification using *M. marinum espA* fs + pSMT3::*espA.strep/espC/espD* or a corresponding empty vector as negative control. **(C)** Overview of generated constructs to analyze the function of the C-terminal domain of EspE. **(D)** SDS-PAGE and immunostaining of Genapol pellet and Genapol supernatant fractions of the *espA* fs mutant expressing the generated constructs. Proteins were visualized with anti-EspE, anti-StrepII, anti-GroEL2 and anti-PGRS antibodies. Data is representative of three independent experiments. **(E)** Hemoglobin release after incubation of sheep red blood cells with *M. marinum* WT and *espA* fs mutant carrying no or the indicated generated constructs after 3 h of incubation. Data shown is based on technical triplicates and is representative of three independent experiments. Significance is indicated relative to the *eccC_b1_* fs mutant: ****<0.0001.

### The disordered C-terminal domain of EspE is important for protein stability and secretion

As shown above, EspE and EspA are predicted to adopt a characteristic alpha-helical structure that mediates interactions with their respective partner proteins EspF and EspC. In addition to this conserved structured domain, both substrates contain a C-terminal domain, for which AlphaFold is unable to predict a secondary structure with high confidence. (not included in Fig. 1F and Fig. 3A). Such poorly structured or intrinsically disordered C-terminal extensions are a common feature of many T7SS substrates. For some of these substrates, it has been shown that the N-terminal domain is required for the secretion while the C-terminus is dispensable for this process (50,51)This suggests that the structurally conserved N-terminal domains are involved in the secretion process, while the variable C-terminal regions execute the specific functions of the substrates. In order to investigate the role of the C-terminal domain of EspE, several deletions in this domain were generated including a complete deletion (EspEΔ224-418), a specific motif of EspE not present in EspA (EspEΔ240-253), and deletion of a motif shared with EspA (EspEΔ389-418) (Fig 3C, Fig. S2). In addition, a construct was generated in which the C-terminal domain of EspE (residue 180-418) was replaced by the equivalent domain of EspA (residue 177-389, resulting in construct EspE-EspA), to assess whether the EspA domain can take over the role of its equivalent domain in host membrane rupture. Upon introduction in the *espE* fs mutant, EspEΔ240-253 and EspEΔ389-418 were stably expressed and secreted comparable to WT levels (Fig. 3D, lane 5, 6, 12, 13). However, and unexpectedly, the complete C-terminal deletion construct (EspEΔ224-418) was not expressed (Fig. 3D, lane 4), indicating that the C-terminal domain is important for the stability of the protein. Intriguingly, expression of EspE could be restored by addition of the C-terminal domain of EspA, but secretion to the surface (Fig. 3D, lane 14) or culture filtrate (Fig. S3) was not restored. This suggests that the C-terminal domain of EspE is not only required for protein stability, but also for recognition and/or transport, likely by mediating interactions with the ESX-1 components and/or other substrates during secretion. The two constructs that showed secretion, i.e., EspEΔ240-253 and EspEΔ389-418, were also able to lyse red blood cells, showing that the deleted motifs are not essential for this activity (Fig. 3E). Overall, our data shows that the disordered C-terminal domain of EspE is important for protein stability and secretion via the ESX-1 secretion system. Although this prevented us from assessing the role of this domain in host membrane lysis, we can conclude that the two investigated conserved motifs are not involved in this process.

### EspE and EspA functionally overlap

To more directly assess whether EspE and EspA have a functional overlap, we produced an *espE/espA* double mutant using the CRISPR-Cas system in the *espE* fs mutant background (Fig. S1E). First, we assess the hemolytic activity of the mutants. This analysis showed that the *espA* fs mutation did not have an impact on the lytic capacity, as it is able to lyse RBCs comparable to the WT in the tested conditions (Fig. 4A). This data is consistent with previous reports by Cronin et al. (37) and Collars et al. (38) and may not be surprising as EspA is hardly expressed *in vitro* based on our mass spectrometry data (Table S2 and S3). The double mutant shows complete absence of lytic activity similar as the *espE* fs mutant, as expected. We subsequently complemented the *espA* and *espE*/*espA* mutants by ectopically expressing *espE/espF*, with *espE* being expressed with a C-terminal Strep-tag, or *espA, espC and espD* from an inducible promoter and with *espA* being expressed with a C-terminal HA-tag. While hemolytic activity of the *espE*/*espA* double mutant could be fully rescued by the complementation with the *espE.strep/espF* plasmid, complementation with the *espA.HA/espC/espD* construct showed activity only in two out of five experiments. This variability was likely due to inefficient EspA production and or secretion, as complementation of *espA* in the fs mutants proved challenging: secretion of EspA-HA was only observed when its expression was driven by an inducible promoter and remained inconsistent, even under these conditions (Fig. S4). These findings suggest that *M. marinum* faces constraints in EspA production and/or secretion, explaining the challenges with observing hemolytic activity by the complementation construct.

**Figure 4.**
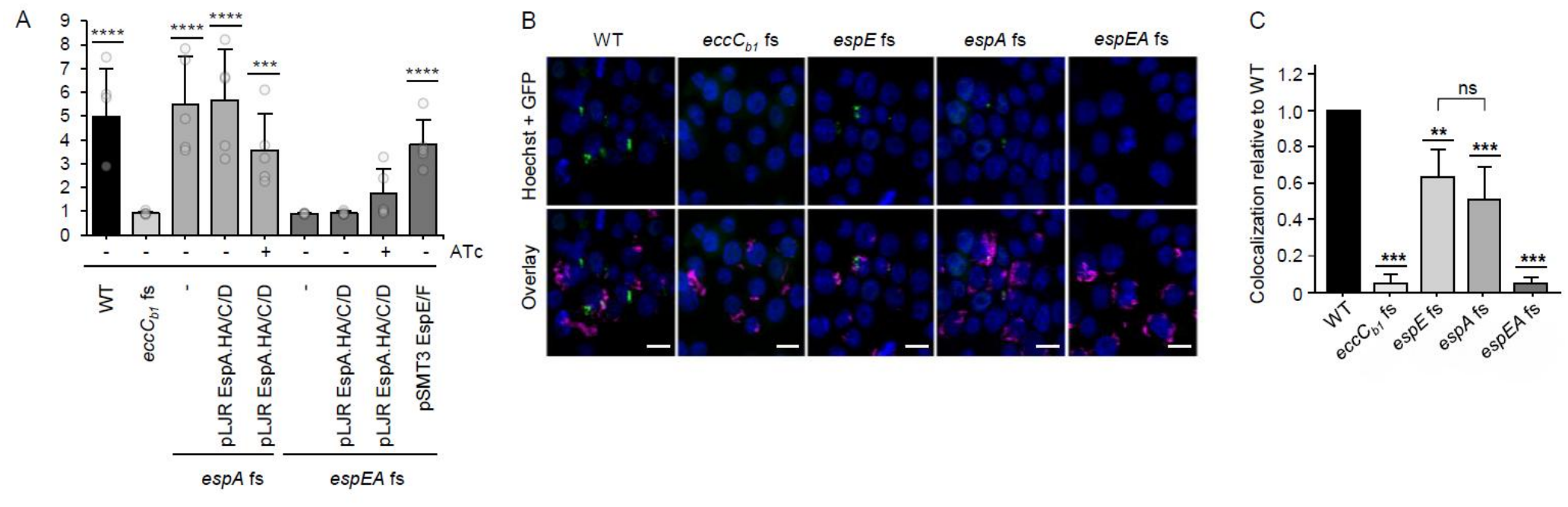
**(A)** Hemoglobin release after incubation of sheep red blood cells with *M. marinum* WT, *eccC_b1_* fs, *espA* fs, and *espEA* fs mutant strains, and *espA.HA/EspC/EspD* complementation strains of the latter two with and without induction by ATc. Bar graph depicts average hemolysis relative to no bacteria after 3 hours of incubation of pooled data. Dots represent data from five independent experiments. Significance is indicated relative to the *eccC_b1_* mutant: **** <0.0001. Error bars are standard deviation of pooled average. Each experiment is based on technical triplicates. **(B)** Microscopic images of murine Raw264.7 cells infections 12 hours post-infection. Cell nuclei are stained with Hoechst (blue), and Galectin-3-GFP is visible in green. The lower panel includes all channels including the bacteria expressing mCherry (Magenta). Scale bar represents 10 μm. **(C)** Quantification of co-localization of bacteria and Galectin-3-GFP signal. Data was obtained by blind analysis of 50,000 cells across three independent experiments, each including two technical replicates. Error bar depicts standard deviation. Significance is indicated relative to the WT: ***<0.001 and ** <0.005.

Recently, Collars et al. reported that *espA* expression is induced by low pH and during infection (38). This suggests that the limited contribution of EspA to host membrane lysis *in vitro* may indeed be due to its low expression under these conditions, whereas its role in membrane disruption could be more substantial during infection when *espA* is upregulated. This could explain why the espE mutant retained wild-type levels of macrophage killing in our assays. We therefore investigated next the role of EspE and EspA in ESX-1-dependent phagosomal membrane damage by *M. marinum*. For this, the murine RAW264.7 macrophage cell line expressing the fusion Galectin3-GFP protein was infected with *M. marinum* WT, the *eccC_b1_* fs, *espE* fs, *espA* fs, and the *espE/espA* double mutant, all expressing mCherry. Galectin-3 is recruited to damaged phagosomal membranes as part of the host membrane repair response, resulting in the formation of GFP-positive foci when expressed as a Galectin-3–GFP fusion protein (52). Phagosomal damage was therefore defined by the co-localization of bacteria (mCherry) and Galectin3 (GFP) within the perimeters of a macrophage and was quantified relative to *M. marinum* WT (Fig. 4C). The absence of a functional ESX-1 system showed minimal colocalization, in line with the fact the system is require for mycobacteria to cause phagosomal damage. Both the *espE* fs and *espA* fs mutant showed reduced but still substantial co-localization, with no significant difference between the two mutant strains, showing both can still damage the phagosomal membrane to some extent. However, the double mutant showed diminished co-localization, comparable to the level of the *eccC_b1_* fs mutant. These findings indicate that EspE and EspA have an overlapping role in the cytosolic translocation of *M. marinum*.

## Discussion

The ESX-1 system is a major virulence factor of pathogenic mycobacteria, such as *M. tuberculosis* and *M. marinum*. However, the mechanisms by which ESX-1 substrates contribute to ESX-1-mediated virulence remain poorly understood. Here, we focused on the mechanism of secretion and the function of the two paralogous ESX-1 substrates EspE and EspA using *M. marinum* as a model organism.

First, by identifying the cytosolic binding partners of EspE and EspA, we showed that both proteins assemble into analogous tetrameric complexes, comprising of the secretion partners EspF and EspC, respectively, their dedicated chaperones EspH and EspD, respectively, and unexpectedly the shared chaperone EspL. Structural predictions show that EspE together with EspF, and EspA with EspC, form a four-helical bundle similar to Esx and PE/PPE substrates, in which the conserved secretion motif YxxxD in the C-terminus of EspF and EspC (53) is in close proximity to the conserved WxG motif in EspE and EspA, respectively, as also seen of other T7SS substrates (53). The heterodimeric chaperone complexes EspH/EspL and EspD/EspL bind to the helical domain of EspE and EspA, respectively, similar to the interaction of the EspG chaperone with PPE substrates (11,12,46). While the importance of *espH* for the stable expression of EspE/EspF in *M. marinum* (54) and of *espD* for EspA/EspC in *M. tuberculosis* (55) has been observed before, *espL* has also been implicated to be important for the stability of EspE/EspF/EspH in *M. tuberculosis* (41) and for EspE in *M. marinum* (42). In addition, previous immunoprecipitation experiments in *M. tuberculosis* showed that the protein interacts with EspD (41). All these observations suggest that EspH, EspD and EspL act as specific chaperones of Esp substrates. Interestingly, they share structural similarities with YbaB, a widely distributed DNA-binding protein in prokaryotes that has also been proposed to mediate protein-protein interactions (54,56,57). Although *in vitro* DNA-binding activity has been documented for EspL of *M. tuberculosis* (56), no direct role of EspL in transcription regulation has been described. In addition, transcription levels of various *esx-1* genes, including *espE, espF espH*, and *espA*, remain unchanged in an *espL* mutant compared with WT *M. tuberculosis* (41). It therefore remains unclear whether these proteins can additionally act as transcription regulators. Collars et al. recently showed pH as an external cue that drive substrate switching, with *espE* mRNA levels decreasing and *espA* expression being induced under acidic conditions (38). Interestingly, the mRNA levels of *espL* remain unchanged in the different conditions, suggesting that EspL is constitutively available to chaperone either EspE or EspA. Combined, these findings suggest an important role for EspL during the infection cycle of *M. marinum*, by ensuring EspE and EspA stability and regulating the timing of their secretion.

Secretion analysis showed that the secretion of EspE, but not its stability, is dependent on its partner EspF. While the importance of EspF for EspE secretion has been shown before (37), here we could narrow down the essentiality to the C-terminal 17 amino acids of EspF that include the YxxxD secretion motif, suggesting EspF is the carrier protein of EspE and guides it via the secretion motif out of the bacterial cell. The fact that we observed that loss of EspE also impairs secretion of EspF supports the notion that both proteins are secreted together. In contrast, all other ESX-1 substrates are still secreted by the *espE* fs mutant at WT levels, consistent with proteomic analysis reported by Cronin *et al*. (37). For EspA, previous studies have similarly demonstrated that its secretion depends on its partner EspC in both *M. tuberculosis* and *M. marinum* (37,58). Interestingly, mutagenesis of the disordered C-terminal domain of EspE demonstrated that also this domain plays a critical role in stability of the protein, similar as observed for the disordered C-terminus of ESX-1 substrate PPE68 (39). This contrasts with other PE and PPE proteins, which C-terminal domains can be deleted without affected protein stability and secretion (50,51). Importantly, substituting the EspE C-terminal domain by the equivalent domain of EspA restored protein stability, but not secretion. Possibly, the C-termini of ESX-1 substrates play an ESX-1 specific function in secretion, by potentially mediating substrate-substrate and/or substrate-machinery interactions. Notably, disruption of *espE* did not affect secretion of the remaining ESX-1 substrates, consistent with proteomic analysis reported by Cronin *et al*. (37), who reported a similar phenotype for an *espA* mutant. This contrasts sharply with the roles of other ESX-1 substrates, as deletion of ESX-1 substrate genes *esxA* or *ppe68* abolishes secretion of all other substrates in *M. marinum*, indicating that these ESX-1 substrates play a central role in the secretion mechanism of all substrates (37,39). EsxA forms a heterodimer with EsxB (39,59–61) and is able to interact with its C-terminus to EccC_b1_ (62). Computational modelling predicts that EspE/EspF is able to interact with EsxA/EsxB, providing a working model for the central role of the Esx pair for secretion (63). In the same hierarchy model, it has also been demonstrated that deletion of EspB, EspK, or EspJ reduce EspE/EspF secretion, while increasing EspA/EspC secretion (37). This may indicate that EspE/EspF compete with EspA/EspC or secretion, perhaps via the EspL chaperone they share. We have performed several virulence assays to mimic the different infection stages of

*M. marinum*. In our hemolysis assays, we showed that EspE is important for contact-dependent host membrane lysis, as the *espE* fs mutant completely lost activity, which we could restore by complementation with the *espE* gene of *M. marinum* or *M. tuberculosis*. In contrast, the *espA* fs mutant showed the same level of hemolytic activity compared to WT *M. marinum*, consistent with previous findings (38). However, while our mass spectrometry analysis detected only minimal levels of EspA and EspC, Collars et al. recently demonstrated that low acidic conditions induce *espA* expression. Under these conditions, an *M. marinum espE* mutant strain regained host membrane-lytic activity (38), indicating that increased EspA production can compensate for the absence of EspE in a low-pH environment. Similarly, although expression and secretion of ectopically expressed *espA* were inconsistent in our study, this construct restored hemolytic activity in the *espE*/*espA* double mutant background to some experiments. Together, these findings suggest that EspA can, under specific conditions, perform a role similar to EspE in host membranes lysis. In line with these observations, assessment of phagosomal membrane damage using Galectin-3 recruitment as a marker revealed a significant reduction in membrane damage in the absence of either EspE or EspA, although membrane-disrupting activity was not completely abolished. Strikingly, the mutant strain lacking both *espE* and *espA* was defective in causing phagosomal rupture, to a similar extent as an ESX-1 core component mutant. This indicates that upon macrophage infection, these paralogous proteins play an overlapping role in damaging the phagosomal membrane at this stage of the infection cycle.

It may be hypothesized that the functional overlap of EspE and EspA is conserved across pathogenic mycobacterial species. However, the contribution of EspE to *M. tuberculosis* virulence remains unresolved due to discrepancies in the literature. It has been demonstrated that deletion of *espE/espF* in *M. tuberculosis* results in an attenuated phenotype in various infection models (64,65). In addition, we showed in this study that complementation of our *M. marinum espE* fs mutant with *espE*/*espF* from *M. tuberculosis* restored the hemolysis to WT levels, showing cross-recognition between ESX-1 systems of the two species and a role in lytic activity of the *M. tuberculosis* proteins in this model. However, *espE* of *M. tuberculosis* has also been shown to be dispensable for EsxA secretion, T-cell immunogenicity, macrophage cytotoxicity, and virulence in a mouse model (65,66). While the contribution of *espE* to *M. tuberculosis* virulence remains unclear, the role of *espA* in ESX-1 mediated secretion of other substrates differs markedly between *M. marinum* and *M. tuberculosis*: whereas *espA* is dispensable for ESX-1 mediated secretion in *M. marinum,* it is crucial for secretion in *M. tuberculosis* (17,20,67). Possibly, EspE and EspA fulfill environment-dependent functions that might be different across mycobacterial species. In *M. tuberculosis*, which has evolved an obligate intracellular lifestyle, virulence might rely primarily on EspA, whereas environmental pathogens such as *M. marinum* may exploit both EspE and EspA to facilitate infection across a broader range of host cells. Based on the presented data and other published observations, we propose a model in which *M. marinum* has adapted to diverse environments through the flexibility of its ESX-1 secretion system, enabling survival in different infection hosts (Fig. 5). In this species, EspE plays a key role in contact-dependent membrane damage in specific environmental niches. Upon internalization or change of external factors this specific activity may become less relevant, resulting in the reduced expression and secretion of EspE. At this stage, expression of EspA/EspC is induced and as EspE/EspF levels drop, EspL is available to interact with this substrate pair. The secretion and activity of EspA becomes more important to continue the infection cycle of *M. marinum* by its role in inducing phagosomal escape, subsequent killing of the infected macrophage and spread of the bacteria to new host cells.

**Figure 5.**
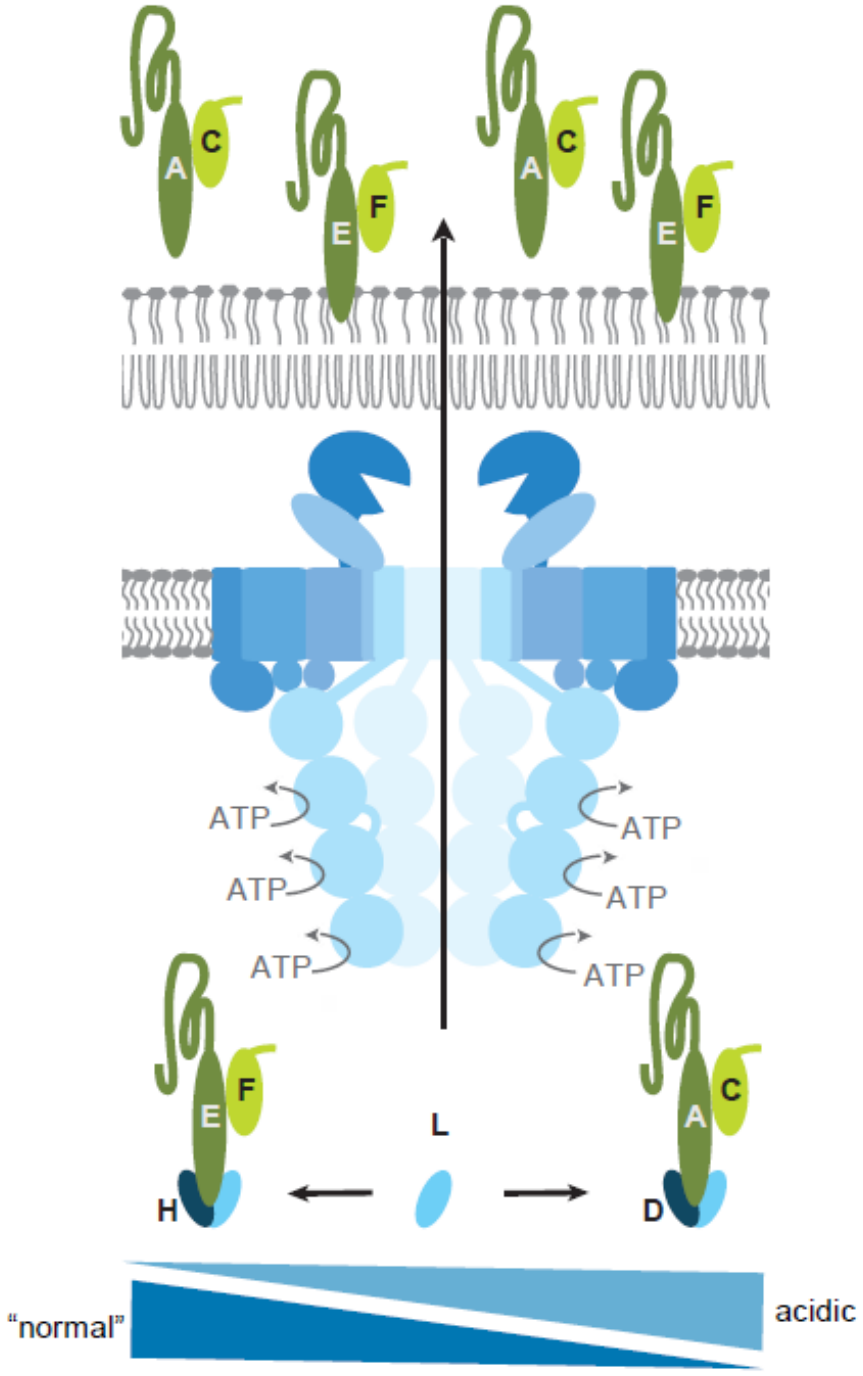
Proposed model for EspE and EspA secretion in *M. marinum*. Model based on data described in this study and previous studies. Figure represents the double membrane of mycobacteria with the ESX-1 secretion complex in the inner membrane (blue). We propose that EspL is used as a share chaperone that orchestrates the secretion of EspE/EspF and EspA/EspC in response to environmental cues.

Overall, our findings on these two paralogous secreted proteins underscore the intricate interplay among ESX-1 substrates, with both their secretion and function being shaped by environmental cues. Further studies will be required to elucidate the mechanistic differences underlying the activities of EspE and EspA among pathogenic mycobacteria.

## Material and methods

### Bacterial strains

Strains described in this study are listed in Table S5. Mycobacterial strains were grown on Middlebrook 7H10 agar with 10% OADC (Difco) or in Middlebrook 7H9 liquid medium with 10% ADC (Difco) and 0.05% Tween 80 (Sigma), unless otherwise specified, and incubated at 30 ^ᵒ^C. Antibiotics were added, when necessary, *i.e.* 50 μg/mL kanamycin (Sigma), 50 μg/mL hygromycin (Roche) and/or 30 μg/mL streptomycin (Sigma). *E. coli* DH5α was used for cloning and was grown on LB agar plates or LB liquid medium at 37 ^ᵒ^C. Antibiotics were added at the same concentrations as described above.

### Generation of frameshift mutants

In order to generate gene-specific mutations, the CRISPR-cas9 technique was applied as previously described by Meijer et al. (47). The designed sgRNAs (Table S6) were ligated in BsmBI-digested pJLR962:Sth1Cas9 backbones. The plasmid was sequenced prior introduction to the parental strain *M. marinum* M via electroporation. The electroporated cells were plated on 7H10 agar plates with kanamycin with or without 200 ng/mL anhydrotetracycline (ATc, IBA Life Sciences) to respectively select for and induce the plasmid. After incubation, formed single colonies were screened for mutations by PCR and sequencing. The integrative pJLR962::Sth1Cas9 plasmid was removed in selected mutants by exchanging it with an empty pMV361 plasmid that integrates at the same site.

### Plasmid Generation

*M. marinum* M and *M. tuberculosis* H37Rv genomic DNA were used as templates for gene amplification by polymerase chain reaction (PCR) with Phusion polymerase (New England Biolabs, NEB) and using primers synthesized by Sigma (Table S7). Nested primers were used to introduce genetic deletions or for the introduction of affinity tags. Generated constructs of *espE* were digested with NheI and BamHI for ligation into the pSMT3 vector. Constructs of *espA* were ligated in the integrative pLJR962 vector after ClaI and HindIII digestion using InFusion (Takara). Restrictions and ligation enzymes were provided by New England Biolabs (NEB). All plasmids were verified by Sanger sequencing (Macrogen) and are listed in Table S8.

### Secretion analysis

*M. marinum* cultures were grown until mid-logarithmic phase (A600 of 1–1.4) and washed with 7H9 liquid medium containing 0.2% dextrose (Millipore) and 0.05% Tween 80 to remove Bovine Serum Albumin (BSA) from the cultures. Cultures were set at an A600 of 0.5-0.6 and grown overnight. Cells were centrifuged for 10 min at 3,000 x *g*, washed and resuspended in phosphate-buffered saline (PBS). Cells were lysed by bead-beating and SDS-PAGE loading buffer (final concentration: 50 mM Tris-HCl pH 6.8, 2% SDS, 10% glycerol, 100 mM DTT and 0.04% bromophenol blue) was added, yielding the pellet fraction (P). Culture medium was passed through a 0.22-μm filter and proteins were precipitated on ice for at least one hour, using 100% trichloroacetic acid (TCA, Sigma) in acetone (J.T. Baker) with 20 mg/mL yeast tRNA (Invitrogen). Samples were spun for 30 minutes at 20,000 x *g*. Precipitated protein pellets were washed with acetone and resuspended in SDS loading buffer, yielding the supernatant fraction (S). Alternatively, a sample of non-lysed bacterial cells was incubated with 0.5% Genapol X-080 (Fluka) in PBS for 30 min with head-over-head rotation at room temperature to extract cell surface-associated proteins. Genapol-treated cells were pelleted, resuspended in PBS and lysed by bead-beating. SDS buffer was added to the lysed sample, yielding the Genapol pellet (GP) fraction. SDS buffer was added to Genapol-treated supernatants, yielding the Genapol supernatant (GS) fraction. All samples were boiled for 10 minutes at 95 ^ᵒ^C and loaded on SDS-PAGE gels.

### Pull-down assay

Intracellular proteins were extracted from cultures grown to mid-logarithmic phase in 7H9 liquid medium containing 0.2% dextrose without Tween80 to maximize protein yield. For the isolation of EspA, the cultures were grown in 7H9 liquid medium that was adjusted to a pH of 5 with MES (Millipore). Mycobacterial cultures were grown until an A600 of ∼1, harvested and washed with PBS before resuspension in 10% glycerol PBS at a concentration of 50-100 OD/mL. Cells were passed twice through a One-Shot cell disrupter (Constant Systems) at 0.83 kbar. Unbroken cells were pelleted by centrifugation at 15,000 x g for 10 min at 4 ^ᵒ^C. The obtained supernatant was centrifuged at 100,000 x g for 1 h at 4 ^ᵒ^C, yielding the cell envelope (pellet) and soluble (supernatant) fractions. Samples of both fractions were boiled in SDS buffer for 10 minutes at 95 ^ᵒ^C before loading on SDS-PAGE gels. Alternatively, soluble fractions were separated under native conditions on 4–16% NativePage protein gels. For the purification of intracellular Strep-tagged proteins, cells were harvested and lysed in 10% glycerol PBS pH 8. Soluble fractions were incubated with 0.1 mg/ml avidin for 10 minutes and spun down, to block and remove naturally biotinylated proteins. Resulting Soluble fractions were incubated with StrepTactin resin (IBA Lifesciences) in batch for 30 min with rotation at 4 ^ᵒ^C. Beads were washed 3x with 10% glycerol PBS pH 8 and proteins were eluted using the same buffer supplemented with 10 mM desthiobiotin (IBA Lifesciences). Samples were taken at each purification step, boiled in SDS buffer for 10 minutes at 95 ^ᵒ^C and loaded on SDS-PAGE gels to check the efficiency of the affinity purification. Elution fractions were also separated on BN-PAGE gels to analyze complex formation. For mass spectrometry analysis of the purified cytosolic complexes of EspE, bands were excised from CBB-stained Native PAGE gels as described below. However, due to low abundance of EspA-complex, the whole elution sample was directly sent for mass spectrometry and prepared according to S-trap method as described below.

### Secretome analysis *espE* fs mutant

To investigate the cell-surface associated proteins, Genapol X-080 extracted material from *M. marinum* M WT and the *espE* fs mutant was prepared for LC-MS/MS analysis as previously described (34,40). To prepare the secreted proteome, the strains were grown to exponential phase in 7H9 medium with 0.2% dextrose and 0.05% Tween80. Culture supernatants were harvested, filtered through a 0.22 μm pore size membrane to remove intact cells, concentrated at 18 ^ᵒ^C using Amicon Ultra-15 Centrifugal 3 kDa molecular weight cut-off membrane and TCA precipitated. All samples were analyzed by SDS-PAGE and CBB staining. Total protein lanes were excised, washed and processed for in-gel digestion as described below.

### Mass spectrometry analysis: in-gel digestion

For mass spectrometry analysis, protein bands were isolated from CBB-stained Native PAGE and SDS-PAGE gels or silver-stained SDS-PAGE gel pieces, cut into ∼1 mm^3^ pieces and transferred to Eppendorf tubes. Gel pieces were washed with water by vortexing for 30 seconds, destained using methanol:50 mM ammonium bicarbonate (1:1 V/V) with intermittent vortexing for 1 min and washed with acetonitrile for 30 seconds by vortexing. Samples were dried in a SpeedVac vacuum concentrator until dry and rehydrated with 12 ng/μL trypsin in 0.01% ProteaseMAX surfactant and 50 mM ammonium bicarbonate and incubated at 50 ^ᵒ^C for 1 hour. Condensates were spun down and trypsin was deactivated by 0.5% trifluoroacetic acid for 15 minutes at 37 ^ᵒ^C. Peptides were analyzed by the Ultimate 3000 nanoLC-MS/MS system (Dionex LC-Packings, Amsterdam, The Netherlands). Proteins were identified from the resulting LC-MS/MS spectra by searching against the UniProt *M. marinum* M complete proteome (ATCC BAA-535M).

### Mass spectrometry analysis: S-trap sample processing

The EspA pulldown fractions were first reduced by the addition of DTT (final concentration 5 mM) and incubated for 15 minutes at 65 ^ᵒ^C. After cooling of the sample, a final concentration of 10 mM iodoacetamide (IAA) was added and stored in the dark for 15 minutes. The sample was brought to a final concentration of 1.1% phosphoric acid. Next, wash buffer was added to allow precipitation of the proteins by vortexing. The samples were transferred to the S-trap column followed by centrifugation (1,400 x *g*, 1-2 minutes). After washing for three times with wash buffer, the column was spun for an additional minute to remove all liquid. In order to digest the protein samples, trypsin (1:10 trypsin to protein ratio) was added to the trapping matrix and incubated overnight at 37 ^ᵒ^C. Columns were centrifuged for 1 minute at 1,400 x *g*. Next, 0.1% formic acid was added to the column followed by centrifugation. This was followed by the addition of 0.1% formic acid/100% acetonitrile. After centrifugation, the extract was dried in a SpeedVac vacuum concentrator. The sample was dissolved in 0.1% formic acid. Peptides were analyzed by the Bruker timsUltra AIP system (Amsterdam, the Netherlands). Proteins were identified from the resulting LC-MS/MS spectra by searching against the UniProt *M. marinum* M complete proteome (ATCC BAA-535M).

### Hemolysis assay

*M. marinum* strains were grown until mid-logarithmic phase (A600 of 1–1.4), washed with PBS and diluted in Dulbecco’s Modified Eagle Medium (DMEM) without phenol red (Gibco, Life technologies). The number of bacteria was quantified by measuring the absorbance at A600 with an estimation of 2.5×108 bacteria in 1 mL of 1.0 OD unit. Defibrinated sheep erythrocytes (Oxoid-Thermo Fisher, the Netherlands) were washed and diluted in DMEM. A total of 4.15×10^7^ erythrocytes and bacteria (1:1 ratio) were added for one reaction of 100 μL in a round-bottom 96 well-plate and incubated at 32 ^ᵒ^C with 5% CO2 after gentle centrifugation for 5 minutes. Cells were resuspended after 3 hours of incubation, centrifuged, and supernatants were transferred to a flat-bottom 96-wells plate and the absorbance at 405 nm was measured to quantify hemoglobin release.

### Cell culture

The human THP-1 and murine RAW264.7 macrophage cell lines were used to test the virulence of strains. THP-1 cells were cultured in RPMI (Gibco) supplemented with 10% heat inactivated fetal bovine serum (HI-FBS, Gibco). Cells were differentiated using 50 mg/mL PMA (Sigma). After two days of incubation, cells were washed with RPMI + 10% HI-FBS and incubated overnight before the experiment. The murine RAW264.7 cell line was cultured in DMEM supplemented with 10% HI-FBS. Both cell lines were incubated at 37 ^ᵒ^C with 5% CO2.

### Phagosomal escape assay

To test the ability of strains to damage the phagosomal membrane after internalization by macrophages, the co-localization of the damage marker Galectin3 and bacteria was investigated. For this assay, the murine cell line RAW264.7 was transfected with the Galectin3-GFP to allow visualization This strain was kindly gifted by Coen Kuijl (unpublished). All bacteria were transformed with the pSMT3::mCherry plasmid via electroporation. RAW264.7 was seeded on sterile coverslips in a concentration of 3.5×10^5^ cells/mL and incubated to adhere overnight*. M. marinum* cultures were grown until mid-logarithmic phase (A600 of 0.8–1.0) and washed with 7H9 liquid medium containing 0.2% dextrose and 0.02% tylaxopol (Sigma) to remove BSA from the cultures. Cultures were set at an A600 of 0.5-0.6 and grown overnight. Cells were centrifuged for 10 min at 3,000 x g and washed in PBS. Infection was performed at an MOI of 3 and stocks were generated in DMEM + 10% HI-FBS. The plate was incubated for 6 hours after which the wells were washed twice and replenished with DMEM + HI-FBS supplemented with gentamycin to kill extracellular cells. The plates were incubated for 12 hours after which the samples were fixed with 4% paraformaldehyde (PFA, Roche). Nuclei were stained with Hoechst (2 μg/mL, Sigma) for 30 minutes. Coverslips were mounted to microscopic slides. Slides were visualized using the Olympic XI83 microscope controlled by CellSens software. Fiji was used for image visualization purposes.

### Macrophage survival assay

To analyze the ability of different strains of *M. marinum* to kill macrophages, an MTT assay was performed. For this assay, THP-1 cells were seeded to 7.5 x 10^3^ per mL in a round bottom 96 well format in RPMI medium supplemented with HEPES, 10% FBS, Penicilin/Streptomycin and PMA to stop differentiation. After three days, the cells were washed and replenished with fresh medium without PMA. The following day, the bacterial infection stocks were prepared. All cultures were grown in 7H9 medium supplemented with 10% ADC and 0.02% tyloxapol and appropriate antibiotics to an A600 of 0.9-1.2. The cells were harvested and washed in PBS. The infection was performed with a MOI of 1, 3 and 5. After 24 hours of incubation all wells were washed with PBS and 100ul of fresh RPMI medium was added. The metabolic activity was measured after 24, 48, and 72 hours of infection. For this, the cells were washed with PBS to remove all extracellular bacteria. Next, 100ul of PBS with 10ul MTT solution was added and placed in the incubator for 3 hours. The colorimetric change was measured via absorbance (490 nm) using a H1 plate reader. All experiments were performed in triplicate and repeated three times independently.

### Statistical analysis

A one-way ANOVA and multiple comparisons using Dunnet’s statistical test were performed for statistical significance of hemolysis and macrophage infections.

## Acknowledgements

We thank Esther Keizer, Nika Ten, Ishita Tripathi-Griesgen and Wilbert Bitter for (technical) advice. This work received funding from an NWO XL grant (to SP; OCENW.XL21.XL21.006), NWO M grant (to MPD; OCENW.M.22.296) and an NWO Veni grant (to CMB; VI.Veni.222.322). The authors declare no conflict of interests.

